# Building a Case to Credit Sub-residual Ozone Treatment for Virus LRVs

**DOI:** 10.64898/2026.12.07.768056

**Authors:** Delaney Snead, Anna Kilts, Mira Chaplin, Lars Andersland, Daniel Gerrity, Charles N. Haas, Brian Pecson, Adam Olivieri, Krista R. Wigginton

## Abstract

Potable reuse has become an increasingly popular water supply augmentation strategy to mitigate the strain of various environmental and societal factors on available water resources. To meet the stringent microbial and chemical requirements in associated regulatory frameworks, potable reuse systems typically employ multi-barrier treatment trains that incorporate conventional and advanced water treatment processes. However, some of the unit processes may be un(der)credited for one or more targets. For example, sub-residual ozonation treatment receives zero virus log reduction value (LRV) credit under conventional Ct frameworks. Developing an alternative crediting framework requires validating water quality or process surrogates that can be monitored in real time and that are tested in multiple water matrices. The inactivation data should be generated using public-health-relevant viruses or conservative bacteriophage surrogates. This study investigated the effectiveness of sub-residual ozone treatment for the inactivation of viruses, using human coxsackievirus B5 (CVB5), as well as candidate surrogate bacteriophages (MS2, T4, and ΦX174). Experiments were conducted in well-characterized secondary wastewater effluents collected from geographically and operationally diverse treatment facilities. The results confirm that ozone treatment at sub-residual concentrations effectively reduces infectious viruses in secondary effluent waters, and that ΦX174 is a representative virus surrogate for CVB5 inactivation in multiple secondary effluents. Statistical modeling of the ΦX174 inactivation data demonstrated that single-parameter models using either O_3_:TOC (>0.2 yields >2 LRVs) or ΔUV_254_ (>0.025 cm^-1^ yields >2.5 LRVs) effectively predict virus inactivation, providing a real-time verification approach for LRV crediting in potable reuse applications.

**GRAPHICAL ABSTRACT:** 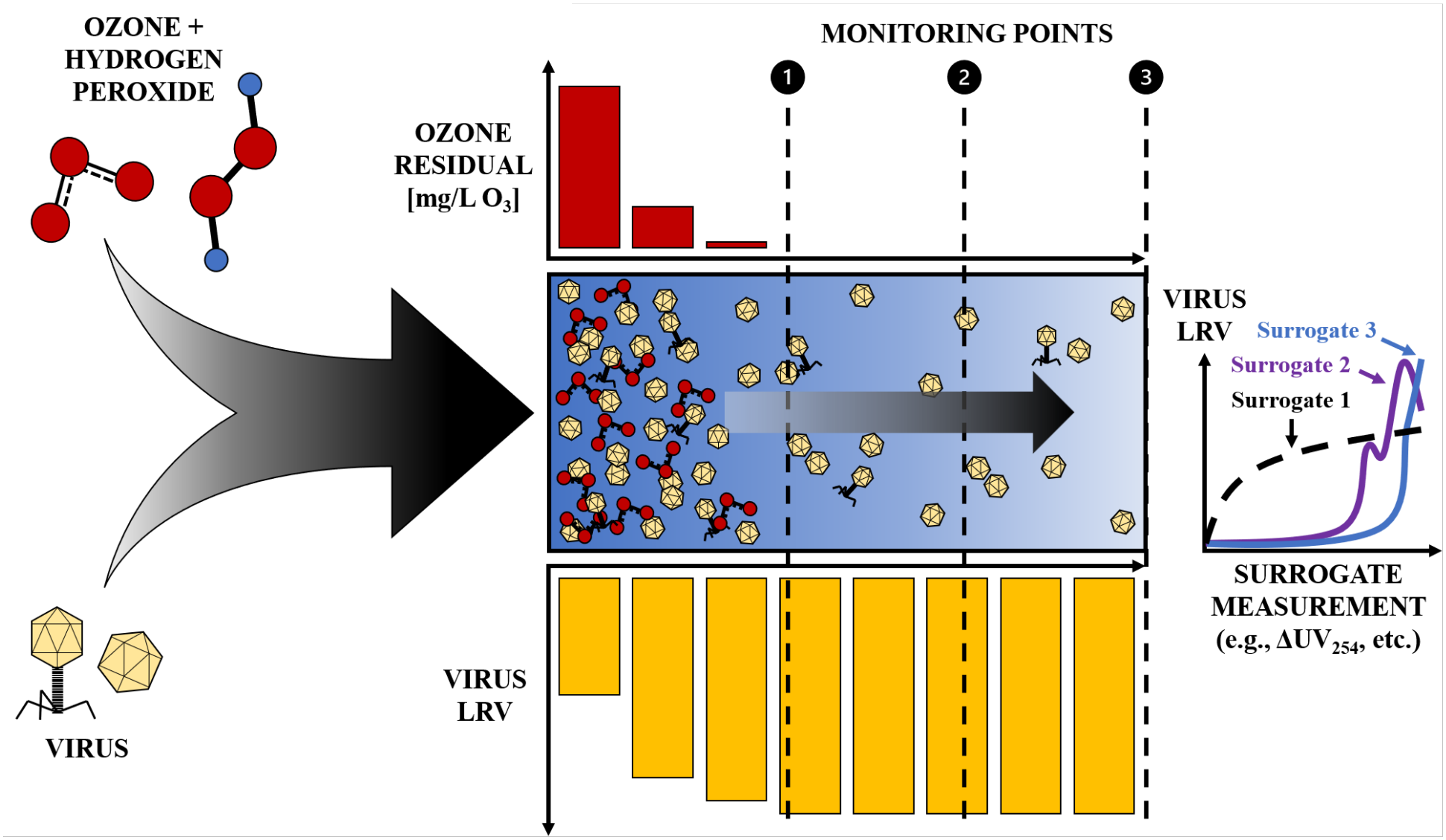

## 1. INTRODUCTION

Water scarcity and security have become a growing global concern as source water quality and quantity continue to decline due to climate change, population growth, and other environmental and societal factors [1], [2]. As a result, adoption of potable water reuse, and more specifically direct potable reuse (DPR), as an alternative water supply augmentation strategy has become increasingly popular [3], [4]. In 2023, Colorado became the first U.S. state to implement formal DPR regulations (5 CCR 1002-11.14), with California (22 CCR 64669.45) and Florida (F.A.C. 62-565.530) following in 2024, and Arizona (18 A.A.C. § R18-9-E828) in 2025. Environmental buffers are limited or nonexistent in DPR systems, which contrasts with indirect potable reuse (IPR) systems that leverage the treatment, perception, and other additional benefits afforded by environmental buffers. This means that DPR systems have shorter response time for detecting and addressing water quality and/or treatment-related issues. This is concerning because chemical and microbial contaminants can cause public health effects even after limited exposure [5]. For example, several studies have reported norovirus outbreaks linked to contaminated recreational water bodies and drinking water [6], [7], largely due to norovirus having a low median infectious dose [8].

To address this issue, potable reuse treatment trains implement a multi-barrier framework that uses traditional and advanced water treatment (AWT) processes to target chemical and microbial contaminants [9]. Colorado requires these treatment frameworks to be capable of inactivating/removing enteric viruses by at least 12 logs, *Giardia lamblia* cysts by at least 10 logs, and *Cryptosporidium* oocysts by at least 10 logs (5 CCR 1002-11.14). In the U.S., California is currently the most stringent, requiring log reduction values (LRVs) of at least 20, 14, and 15 for viruses, *Giardia*, and *Cryptosporidium*, respectively. At a minimum, California systems need to continuously demonstrate reductions of 16, 10, and 11 logs, respectively (22 CCR 64669.45). Among these pathogens, virus reduction is a primary concern because viruses are often found at elevated concentrations in raw wastewater and can be highly infectious [10], [11].

Traditionally, reverse osmosis (RO) has been a central unit process in potable reuse treatment trains due to its ability to remove a broad range of chemical and biological contaminants from water. However, the high capital and operational costs associated with RO-based advanced treatment (RBAT) have motivated many utilities to consider carbon-based advanced treatment (CBAT) as an alternative (Noibi et al., 2020). These treatment trains typically rely on ozonation followed by biologically activated carbon (BAC) as a primary barrier for contaminant removal. In CBAT systems, ozone (O_3_) is applied to oxidize bulk organic matter and trace organic compounds, transforming them into more biodegradable products that can be removed during downstream biofiltration to reduce total (TOC) or dissolved organic carbon (DOC) concentrations [12], [13]. Other systems use O_3_ or O_3_-BAC to degrade pesticides, as a pretreatment approach for membranes, and for their other ancillary benefits [14], [15].

Some O_3_-BAC systems apply low ozone doses to ensure complete demand/decay prior to reaching the downstream BAC process, to limit bromate formation, and/or to reduce operational costs. Due to the high reactivity of ozone with wastewater constituents (e.g., effluent organic matter and nitrite), ozone is rapidly consumed in many potable reuse applications, and a measurable dissolved ozone residual can be difficult to sustain. This is particularly true in low-dose applications, which can be described in the context of O_3_:TOC (or O_3_:DOC) ratios ranging from approximately 0.1 to 0.4 mg O_3_/mg C. Gamage et al. (2013) noted that O_3_:TOC ratios greater than ∼0.3 were necessary to achieve a measurable dissolved ozone residual in their bench-scale ozone system, even though they still observed up to 4-log MS2 bacteriophage inactivation in the absence of a measurable ozone residual. Even though sub-residual ozone approaches can achieve considerable virus inactivation [9], virus LRV credits cannot be awarded under the U.S. Environmental Protection Agency’s (EPA) Ct-based disinfection framework. The Ct framework defines disinfection performance as a function of the residual disinfectant concentration (C), the effective contact time (t), and other aspects of the ozone contactor design. In the absence of a measurable ozone residual, low-dose ozonation in potable reuse treatment trains does not meet the requirements for earning virus LRV credits under existing EPA guidance [16], [17]. Another related challenge for DPR is the fact that EPA Ct frameworks for conventional drinking water are often presented with a 4-log ‘ceiling’ on virus inactivation [18], whereas DPR regulatory frameworks typically allow up to 6-log inactivation if justified by available data (22 CCR 64669.45(a)(2)).

Several studies have demonstrated virus inactivation under conditions in which an ozone residual would not be detectable in a typical water treatment process [9], [19], [20], [21], [22], [23]. For example, Wolf et al. (2018) demonstrated multi-log virus inactivation at ozone exposures less than 1.6*10^-3^ mg•min/L [24]. Likewise, Torii et al. (2020) reported that 4-log virus inactivation occurs for many viruses in laboratory buffers at Ct values less than approximately 2.7*10^-3^ mg•min/L [25]. Hogard et al. (2023) demonstrated >2 LRVs for male-specific and somatic coliphages at a single-point ozone exposure of 0 mg•min/L [21]. These results illustrate that substantial virus inactivation can occur at low ozone exposures that may be practically incompatible with detection of a residual, especially when treating wastewater effluent (e.g., in the context of potable reuse). Ideally, these virus LRVs could be realized and credited through a regulatory framework that does not rely on a conventional Ct approach.

In lieu of Ct, alternative frameworks for demonstrating virus inactivation and earning virus LRV credits could rely on surrogate parameter measurements capable of predicting virus inactivation in near real time. For example, Gerrity et al. (2012) and Gamage et al. (2013) demonstrated correlations between MS2 bacteriophage inactivation and reductions in ultraviolet absorbance at 254 nm (ΔUV_254_) and total fluorescence (ΔTF) across secondary effluents from several wastewater treatment facilities [9], [20]. Wolfe et al. (2019) extended these relationships by incorporating human enterovirus coxsackievirus B5 (CVB5) in addition to MS2, examining relationships with O_3_:DOC, ΔUV_254,_ and carbamazepine concentrations in surface water and secondary effluent [26]. Combined, these studies suggest that surrogate measurements that are amenable to near-real-time monitoring in large-scale potable reuse treatment trains can be translated into estimates of virus inactivation in wastewater effluents (i.e., in lieu of Ct values). Previous studies have primarily collected virus inactivation data for O_3_:TOC ratios in the range of 0.25 - 1.5 [9], [20], [21], [22] and have not specifically evaluated the narrow sub-residual dosing range (e.g., 0.1 - 0.4), which is critical for developing a sub-residual ozone crediting framework. Furthermore, the existing literature has largely relied on a limited set of viruses (particularly bacteriophages) in wastewater effluent. A dataset that evaluates a variety of water quality parameters and viruses, encompassing human enteric viruses and bacteriophages that might serve as representative surrogates, facilitates characterization of improved relationships between predicted and observed LRVs and could serve as the foundation of a future crediting framework.

Virus LRV frameworks should be generated using robust datasets collected with a virus that is most resistant to the treatment process in question and directly relevant to public health. A historical example is adenovirus [27], [28], which is resistant to UV disinfection and consequently served as the basis for UV disinfection crediting. The original EPA framework for crediting ozone disinfection on the basis of Ct was established using poliovirus type 1 (PV1) and was based on a small dataset encompassing varying pH and temperature conditions [29]. Since then, multiple studies have suggested that other human enteric viruses, such as CVB5, are more resistant to oxidants than PV1 [29], [30]. Furthermore, the PV1 dataset cannot be easily expanded due to stringent controls in working with infectious poliovirus (ISO 35001:2019) [31].

In addition to identifying and studying a representative reference pathogen, such as CVB5, there is value in identifying candidates that could serve as surrogates, or organisms that can be used as a proxy to study pathogen fate in a variety of environments and contexts [28]. Generating datasets with human enteric viruses, particularly to assess their infectivity, is inherently low throughput due to a combination of stringent biosafety requirements and the resources and time required for tissue culture methods. Additionally, the high detection limits, or limited sensitivity, associated with these tissue culture methods makes it difficult to interrogate the full range of possible LRV credits for a given disinfection process (e.g., 0 to 4 for conventional drinking water or 0 to 6 for potable reuse). Generating large datasets with bacteriophage surrogates is therefore much more feasible. MS2 is, by far, the bacteriophage with the most existing data; however, research indicates that MS2 is more susceptible to ozone than enteric viruses of interest in some waters [24], [25], [26], thereby suggesting that crediting frameworks based on MS2 may not be sufficiently conservative or protective of public health. Other bacteriophages with different biophysiochemical attributes, such as ΦX174, may be more conservative than MS2 and more similar to human enteric viruses [23], [25]. Demonstrating this would be in concordance with the benchmarking and validation surrogate identification framework presented in Sinclair et al. (2012) that recommends a surrogate be the most “resistant, persistent, and robust” compared to a target pathogen when exposed to the same treatment [28]. A conservative bacteriophage surrogate will need to be identified and validated to justify a regulatory crediting framework that could be applied to sub-residual ozone treatment in potable reuse applications. Because the relative susceptibility of viruses can differ depending on the water and dosing conditions, such a surrogate must necessarily be evaluated under a wide range of relevant water quality and treatment conditions [9], [26].

The purpose of this study was to address the contribution of sub-residual ozone to virus inactivation. We report the inactivation of the conservative human enteric virus CVB5 alongside multiple candidate surrogate bacteriophages (MS2, T4, and ΦX174), under targeted sub-residual ozone dosing conditions (O_3_:TOC ratios of 0.1–0.4), across four secondary wastewater effluents, and in tandem with critical water quality parameters (ΔUV_254_ absorbance). The resulting dataset was used to identify a representative and conservative bacteriophage surrogate for human pathogenic viruses and to link commonly measured treatment process and water quality parameters to virus inactivation behavior. Ultimately, the dataset can help establish an alternative crediting framework for virus inactivation in the absence of a measurable ozone residual.

## 2. METHODS

### 2.1 WATER MATRICES

Unfiltered secondary effluent was collected as grab samples from four wastewater treatment facilities located in Ann Arbor, MI (Plant A), Ypsilanti, MI (Plant B), San Diego, CA (Plant C), and Hampton Roads, VA (Plant D). Details of the treatment processes for the four treatment plants are provided in the SI (**Figure S1**). All collected wastewater samples were stored at 4°C and analyzed within 48 hours of collection. Prior to water quality measurements and experiments, the sample pH was adjusted to 7.0, and the temperature was adjusted to 22°C. Previous literature illustrates a relatively small impact on virus inactivation for the pH and temperature ranges typical of advanced water treatment (**Method S1**). Water quality parameters of the collected wastewater, including electrical conductivity, total alkalinity, TOC concentration, UV_254_ absorbance, turbidity, and nitrogen speciation (NO_3_^-^, NO_2_^-^, and NH_4_^+^), were measured using standard methods (**Table S1**). These were collected using the equipment listed in **Table S2**.

### 2.2 BENCH-SCALE OZONATION EXPERIMENTS

Batch reactor experiments were conducted to evaluate the inactivation of viruses in wastewater effluent samples under varying ozone dosing conditions. Each experiment consisted of three continuously mixed batch reactors containing a total volume of 150 mL and conducted in parallel [32]. The purpose of the first reactor was to measure ozone decay throughout the experiment as well as the UV_254_ absorbance at the end of the experiment (reactor A; **Figure S2**). The purpose of the second reactor was to measure infectious virus decay in the absence of ozone, as well as the UV_254_ absorbance at t = 0 (reactor B; **Figure S2**). The purpose of the third reactor was to measure virus inactivation due to ozonation (reactor C; **Figure S2**). The difference between the initial and final UV_254_ absorbance measurements were then used to calculate absolute ΔUV_254_; relative ΔUV_254_ is more sensitive to small changes in initial/baseline UV_254_ measurements coupled with the relatively low ozone doses evaluated in this study [33]. All reactors were maintained at 22°C using a stirred water bath. Collectively, these three batch reactors enabled measurement of dissolved ozone residuals, ΔUV_254_, and virus inactivation over time.

Ozone was generated for each individual experiment from compressed oxygen with a NANO 15 ozone generator (Absolute Ozone, Edmonton, AB, Canada). The resulting ozone gas was continuously bubbled into 3 L of Millipore water in a continuously-mixed, water-jacketed glass reactor maintained at 4 to 5°C (**Figure S3**). The reactor was acclimated for a minimum of 20 minutes, allowing the stock ozone concentration to stabilize before the stock concentration was measured. Ozone stock concentrations were measured in triplicate using the indigo trisulfonate colorimetric method detailed in Standard Method 4500-O_3_ [34]. The ozone stock concentrations ranged from 18 to 25 mg/L. Generated ozone stocks were used immediately.

To initiate the experiments, aliquots of the ozone stock solution were spiked into the well-characterized wastewater samples in reactors A and C. Ozone was added to each reactor to achieve the desired mass-based O_3_:TOC ratio in the samples following virus and ozone dosing; the reported O_3_:TOC ratios incorporate a correction for the measured wastewater nitrite concentrations ((O_3_:TOC)_mass, target_ = ([O_3_]_Applied_ - α[NO_2_^-^])/[TOC] where α = 3.43 since nitrite was measured using units of mg/L-N) [20]. The initial ozone doses ranged from 0.74 to 4.84 mg/L to target O_3_:TOC ratios of 0.1 to 0.4. In reactor B, Millipore water was added in equivalent volume aliquots in lieu of the ozone stock solution. Virus stocks were added to all three reactors to achieve a target virus concentration of approximately 10^7^ plaque forming units (PFU)/mL for the bacteriophages and 10^6^ most probable number of cytopathic units (MPNCU)/mL for CVB5. To maintain consistent wastewater dilution across reactors, the volume of ozone stock required for the highest O_3_:TOC ratio defined the total spike-in volume for all reactors. For reactors having less ozone stock (i.e., with lower O_3_:TOC ratios), Millipore water was added to bring the total spiking volume to the same value.

To evaluate the potential for particle-associated virus shielding in secondary effluent, limited preliminary experiments with MS2 were conducted comparing unfiltered secondary effluent to samples filtered through a 0.45 μm polyethersulfone (PES) membrane. After observing nominal particle shielding effects similar to what was demonstrated in past studies [9], [20], [22], all subsequent experiments were performed with unfiltered secondary effluent to represent real-world conditions typical of ozonation in potable reuse treatment trains.

Following the addition of ozone (reactors A and C) and/or Millipore water (reactor B), 1 mL samples were collected from the reactors using gas-tight syringes at time points ranging from 10 to 300 seconds. Samples from reactor A were immediately analyzed for ozone residuals using the indigo trisulfonate colorimetric method according to Standard Method 4500-O_3_ [34]. A final 2 mL sample was taken from reactor A at the last timepoint and used for UV_254_ analysis [9]. Individual 1 mL samples from reactor C were quenched with 0.5 mL of a 100 mg/L sodium thiosulfate solution [34]. These samples, as well as samples collected from reactor B, were stored on ice for up to 24 hours until the infectious viruses were quantified. Bacteriophages were quantified with the double agar layer plaque assay and CVB5 was quantified with a most probable number (MPN) assay [35], [36]. Sampling syringes were rinsed three times with Millipore water between sampling time points.

Each experimental condition (wastewater source, O_3_:TOC dose, virus) was conducted in at least duplicate. These replicate experiments were conducted on different days and with wastewater collected on different days to incorporate wastewater variability and any laboratory conditions that may impact the results.

### 2.3 INITIAL O_3_ AND VIRUS INACTIVATION TO CONFIRM SUB-RESIDUAL CONDITIONS

Initial experiments were conducted to establish ozone demand/decay kinetics in the wastewater samples under different ozone dosing conditions (i.e., O_3_:TOC ratios) and to assess whether the viruses continued to exhibit inactivation after the ozone residual was below the detection limit. In these experiments, the ozone was added to Plant A’s secondary effluent samples at O_3_:TOC ratios of 0.1, 0.3, and 0.5. Ozone and virus concentrations were measured at timepoints of 0, 15, 30, 60, 120, and 300 seconds; ozone was depleted by the final timepoint (**Figure S4**).

### 2.4 VIRUS PROPAGATION, PURIFICATION, AND ENUMERATION

Bacteriophages MS2 ((+)ssRNA), T4 (dsDNA), and ΦX174 (ssDNA) were selected as human enteric virus surrogates representing three different viral genome types (**Table S3**). MS2 (ATCC 15597-B1) and T4 (ATCC 11303-B4) were propagated in *Escherichia coli* American Type Culture Collection (ATCC) 15597 and *E. coli* ATCC 11303, respectively. MS2 and T4 were added to yeast-tryptone liquid medium containing their respective bacterial hosts at a concentration of 10^7^ PFU/mL (MOI: 0.6 and 0.33, respectively) and allowed to propagate at 37°C for 5 hours. The resulting viruses were concentrated and purified using polyethylene glycol (PEG) precipitation and chloroform extraction [37]. Briefly, 5 mL of chloroform was added to the 1-L solutions, and then the solutions were centrifuged at 4,000×*g* for 15 minutes. The phage-containing supernatant was then added to a 10% w/v solution of PEG and 0.5 M NaCl and stored unstirred overnight at 4°C. The next day, the solution was centrifuged at 10,000×*g* for 45 minutes and 4°C to pellet the virus. The supernatant was discarded and the virus-containing pellet was soaked in phosphate-buffered saline (PBS; 5 mM NaH_2_PO_4_, 10 mM NaCl, pH 7.4) for 3 hours. The suspension was then centrifuged for 7 minutes at 10,000×*g* and 25°C. The resulting phage-containing supernatant was again combined with chloroform (10 mL), and then the mixture was centrifuged for 10 minutes at 3,000×g. The top aqueous layer containing the phage was collected and filtered through a 0.22 μm PES membrane (Millipore).

Bacteriophage ΦX174 (13706-B1) was propagated in *E. coli* ATCC 13706 using a soft agar propagation method described previously [38]. ΦX174 and host were added to double-layer nutrient broth agar plates at an approximate concentration of 10^3^ PFU/mL (MOI: 0.1) and incubated at 37°C overnight. The soft agar was removed from the plate the next day, combined with 3 mL of PBS, and stored at 4°C for two hours. Chloroform was then added to lyse any remaining host cells, and the solution was centrifuged at room temperature and approximately 200×*g* for 25 minutes. The resulting supernatant was then successively filtered through 0.45 μm, 0.22 μm, and 0.1 μm PES filters, and the final filtrate was concentrated with 100 kDa Amicon Ultra-15 Centrifugal filter units (MilliporeSigma). The bacteriophages were enumerated with the double agar layer method and expressed in units of PFU/mL [35], [37]. The final MS2 (∼10^12^ PFU/mL), T4 (∼10^10^ PFU/mL), and ΦX174 (∼10^10^ PFU/mL) virus stocks were all suspended in PBS and stored at 4°C until use.

CVB5 Faulkner strain (ATCC VR-185) stocks were propagated in LLC-MK2 cells (ATCC CCL-7; **Table S3**). The cells were grown in Gibco Media 199 (M199) containing Earle’s salts (Thermo Fisher 11-150-059) with 1% horse serum (Sigma-Aldrich H1270), 10 mL/L of 10,000 U/mL penicillin-streptomycin (Thermo Fisher 15-290-018), and 1 mL/L of 250 mg/L amphotericin B (Thermo Fisher 15-140-122). The cells were grown at 37°C under 5% CO_2_-saturated conditions [39], [40]. CVB5 stocks were propagated by inoculating a 75 cm^2^ flask of ≥90% confluent monolayers of LLC-MK2 cells and fresh media with approximately 10^3^ MPNCU/mL and then incubated until CPE was observed, typically within 4 to 5 days. The flasks were then subjected to three freeze-thaw cycles to induce cell lysis and subsequently centrifuged for 10 minutes at 3,500×*g* to remove cell debris. The supernatant was concentrated with 100 kDa Amicon Ultra-15 Centrifugal filter units (MilliporeSigma) and buffer-exchanged by passing PBS (pH 7.4) through the filter unit three times. Stock concentrations were generally between 10^8^ - 10^9^ MPNCU/mL. LLC-MK2 cells were routinely tested for mycoplasma using the Universal Mycoplasma Detection Kit (ATCC 30-1012K) to confirm that they remained free of contamination. More details can be found in **Method S3** of the SI.

CVB5 stock and samples were quantified by observing CPE across five replicates of 10-fold serial diluted samples, with infectious titers estimated using an MPN approach and expressed as MPNCU/mL (Carratalà et al., 2015; Torii et al., 2024). CVB5 concentration was calculated using the MPN CRAN package (version 0.3.0) in R. All MPN values were bias-adjusted to account for the intrinsic and statistical bias associated with small sample sizes [41], [42].

### 2.5 DATA ANALYSIS

All analyses were conducted using R version 4.4.2. The secondary effluent water quality data included in this study and the associated analysis code are available at https://github.com/dnsnead/wigginton_sub_residual_ozone.

## 3. RESULTS & DISCUSSION

### 3.1 VIRUS INACTIVATION UNDER LOW OZONE DOSES

We first conducted limited experiments with MS2 to assess if the particles present in secondary effluent protected the viruses from ozone exposure. Our results indicated that filtration did not have a statistically significant impact on MS2 LRVs under the tested sub-residual ozone doses (**Figure S5**). This finding is consistent with recent bench- and pilot-scale studies showing that suspended solids removal via filtration only provided a minor (if any) increase in virus inactivation during ozone treatment in high-quality and fully nitrified secondary effluents [9], [20], [22]. Based on these results, unfiltered secondary effluent samples were used in all subsequent experiments.

Within these unfiltered samples, we monitored the concurrent decay of dissolved ozone and inactivation of MS2 and T4 coliphage for O_3_:TOC ratios ranging from 0.1 to 0.5. Dissolved ozone concentrations dropped below the detection limit within approximately 15-120 seconds for all tested doses (**Figure S4**), and no virus inactivation was observed after the disappearance of an ozone residual. This finding contrasts with observations of substantial *Giardia muris* inactivation in lake water post-residual disappearance [43]. Based on the observation that there was no virus inactivation once the dissolved ozone residual had been completely depleted, we report LRVs from the 120 second timepoint to represent total inactivation achieved by the applied dose. We characterized this dosing regimen as “sub-residual” because a measurable ozone residual was not sustained. In ozone contactors with a dissolution chamber, the chamber contact time is typically 2–4 minutes and is often excluded from disinfection credit calculations. Even if dissolution chambers were optimized to enhance treatment, their contribution would receive, at most, limited disinfection credit (≤1-log reduction credit) [44].

We next conducted ozone experiments with all four viruses (MS2, T4, ΦX174, & CVB5) in well-characterized wastewater effluent samples from Plant A (**Table S4**). Ozone was dosed at four O_3_:TOC ratios: 0.1, 0.2, 0.3, and 0.4. Measurable virus inactivation occurred for every virus at every tested dose (**Figure 1**). For each virus, observed inactivation increased with O_3_:TOC ratio. At an O_3_:TOC ratio of 0.1, all viruses were inactivated between 0.5 and 2 logs. When the O_3_:TOC ratio increased to 0.2, inactivation of all viruses was between 2 and 4 logs. At an O_3_:TOC ratio of 0.3, all viruses exhibited an LRV of >4, with several replicates for MS2 and T4 exceeding the experimental dynamic ranges. Finally, at an O_3_:TOC ratio of 0.4, inactivation of all viruses exceeded an LRV of 4; however, the exact inactivation values were indeterminable because the bacteriophage and CVB5 culture assay limits were reached. For more information on the dynamic range of each virus assay, refer to **Method S2**.

**Figure 1.**
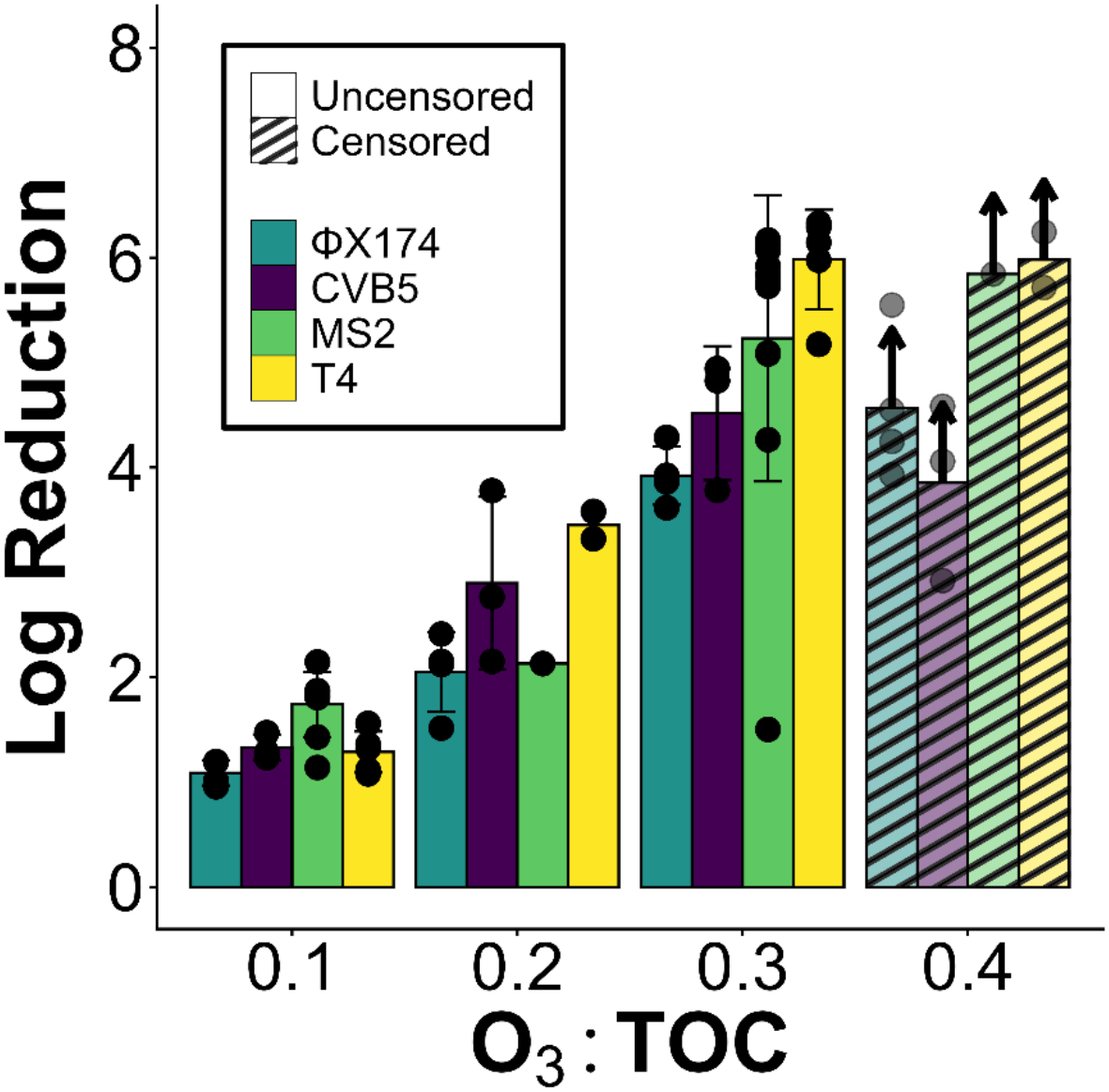
Ozone inactivation of viruses under sub-residual conditions. Experiments were conducted in secondary effluent samples collected from Plant A. MS2, ΦX174, T4, and CVB5 were added to samples at initial concentrations of approximately 10^7^ PFU/mL for bacteriophages and 10^6^ MPNCU/mL for CVB5. Data points represent log reduction values (LRVs) for individual experimental replicates, and bars represent the average of two or more replicates, except for MS2 at an O_3_:TOC ratio of 0.2, for which n = 1. When the post-treatment virus concentration was below the assay’s limit of quantification (LOQ), an imputed concentration of 0.5×LOQ was used to calculate the LRV, log_10_(N_0_/(0.5×LOQ)), where N_0_ is the initial virus concentration. These censored data points are shown as translucent to indicate that post-treatment concentrations could not be quantified and that the exact extent of inactivation could not be determined. Additional details are provided in **Method S2**. At an O_3_:TOC ratio of 0.4, all replicates for each virus were censored; therefore, the bars for this condition alone are both striped and translucent. Error bars represent ±1 standard error from the mean and are displayed for all bars where there are more than two unaveraged values (n > 2).

These results align with previous studies reporting virus inactivation at sub-residual doses in secondary wastewater effluent. For example, Hogard et al (2024) reported approximately 2- to 4-log inactivation of male-specific and somatic coliphages with an O_3_:TOC ratio of 0.25 [22], and Gamage et al. (2013) reported between 1- and 4-log MS2 inactivation for the same ozone dosing ratio [9]. Wolf et al (2019) reported a similar inactivation range of 2-3 logs but included both MS2 and CVB5 and reported the dose based on DOC instead of TOC (i.e., O_3_:DOC ratio of ∼0.25) [26]. In some cases, DOC concentrations may be lower than for TOC, specifically when particulate organic carbon is present, so inactivation achieved at an O_3_:TOC ratio of 0.25 might be higher than the reported 2 to 3 logs for an O_3_:DOC ratio of 0.25. That being said, DOC and TOC are often similar for secondary effluent [45], which means that O_3_:TOC and O_3_:DOC can generally be used interchangeably in these applications.

These findings confirm that current regulatory reliance on an ozone Ct framework can result in significant virus inactivation remaining uncredited. Sub-residual ozone currently earns 0 LRV credits under traditional frameworks, but our results suggest that between 1 and 6 logs of virus inactivation are achievable in this dosing range. The California Code of Regulations, Title 22, Section 64669.45(a)(2) limits any single process in a DPR treatment train to a maximum LRV credit of 6 logs (22 CCR § 64669.45(a)(2)), although there is a question of whether DPR systems will be credited with virus LRVs >4 considering that current EPA disinfection guidance is often capped at the 4 logs relevant to conventional drinking water systems. Also, some DPR regulatory frameworks allow for LRV credits as low as 0.5 (e.g., Arizona) (18 A.A.C § R18-9-F832(B)(4)), while others require at least 1-log reduction prior to justifying LRV credits (e.g., California) (22 CCR § 64669.45(a)(2)). These regulatory caps imply that sub-residual ozone treatment could be un(der)credited by 0.5 to 6 logs of virus inactivation due to the absence of a measurable or regulatory compliant ozone residual. Thus, these findings provide strong motivation for alternative virus crediting frameworks that do not require a measurable ozone residual, particularly for systems seeking to reduce capital and operational costs, limit treatment train complexity, and/or reduce adverse impacts on water quality (e.g., bromate formation). Note that this may be limited to virus LRV credits, as the other reference pathogens relevant to potable reuse (i.e., *Giardia* and *Cryptosporidium*) may only exhibit measurable inactivation upon extended exposure to dissolved ozone (i.e., high ozone Ct values).

### 3.2 SURROGATE IDENTIFICATION

To develop a crediting framework for viruses under sub-residual ozone conditions, it is necessary to identify a surrogate virus that reasonably represents the inactivation behavior of relevant human viruses. CVB5 was selected as the reference pathogen in this study because it is a human enteric virus that has historically been listed on the EPA’s Contaminant Candidate List (CCL1-CCL5) and exhibits high resistance to chemical disinfection (including ozone) compared to other viruses [30], [46]. However, high-throughput experiments with human viruses, such as CVB5, are constrained by laboratory biosafety requirements, the resource-intensive nature of working with tissue culture methods, and limited experimental dynamic ranges due to typically low achievable virus stock concentrations [28]. Bacteriophages MS2, T4, and ΦX174 were therefore compared to CVB5 as potential high-throughput surrogates because they can be handled safely, propagated and enumerated efficiently, and tested across broader dynamic ranges.

The initial experiments in Plant A wastewater provide insight into the relative susceptibility of the viruses to sub-residual ozone treatment. Across the tested O_3_:TOC ratios, the results showed that the mean LRV for ΦX174 was always lower (more conservative) than the mean LRV for CVB5. However, with only duplicate measurements, we could not assess the statistical significance of these differences (**Figure 1**). The mean LRV for MS2 was greater than for CVB5 under two of the three quantifiable conditions (O_3_:TOC = 0.1 and 0.3; O_3_:TOC = 0.4 exceeded the dynamic range). Likewise, the mean LRV for T4 was greater than for CVB5 for O_3_:TOC ratios of 0.2 and 0.3 (O_3_:TOC = 0.4 exceeded the dynamic range). These data suggest that MS2 and T4 are insufficiently conservative relative to CVB5 under some dosing scenarios, but ΦX174 is consistently more resistant to ozone than CVB5, highlighting its potential as a surrogate for LRV crediting.

We note that most of these were not paired bacteriophage experiments; in other words, the experiments for the different viruses were conducted in wastewater collected on different days, and there were day-to-day differences in the measured wastewater characteristics. Because laboratory throughput constraints prevented the simultaneous evaluation of all target viruses in every run, MS2 was utilized as a consistent addition across all experimental batches. In each set of experiments involving a specific wastewater, MS2 was spiked into a subset of parallel reactors alongside either CVB5, T4, or ΦX174. This provided a common reference point for the experiments conducted in wastewater collected on different days and provided a dataset of paired comparisons (**Figure 2A**).

**Figure 2.**
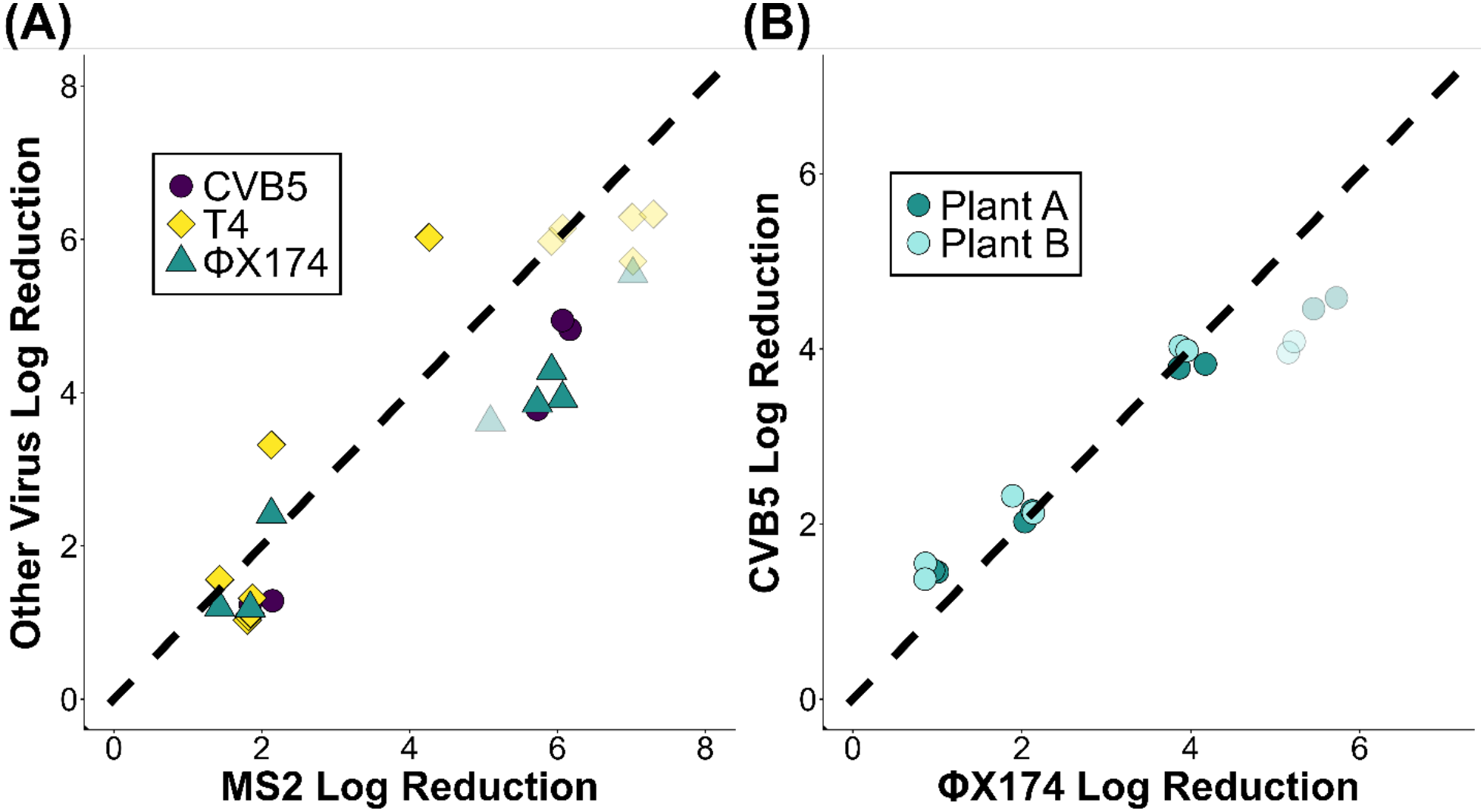
A) Virus inactivation of ΦX174, T4, and CVB5 in paired MS2 ozone disinfection batch reactor experiments with secondary effluent from Plant A and exposed to the same experimental conditions. B) ΦX174 virus inactivation compared to CVB5 inactivation in paired sub-residual ozone disinfection batch reactor experiments with secondary effluent from Plants A and B. ΦX174 and CVB5 were added to the same sample in parallel batch reactors and treated simultaneously. A dashed identity line (1:1) is displayed on both plots. Translucent data points indicate that one or both LRVs are outside the respective virus’ dynamic range and thus censored. Briefly, when the post-treatment virus concentration was below the assay’s limit of quantification (LOQ), an imputed concentration of 0.5×LOQ was used to calculate the LRV, log_10_(N_0_/(0.5×LOQ)), where N_0_ is the initial virus concentration. These values are estimates rather than exact measurements of inactivation. Additional details are provided in **Method S2**.

The results from the paired MS2 experiments demonstrate that MS2 was consistently more susceptible to ozone disinfection than CVB5 and ΦX174. Specifically, MS2 inactivation was greater than CVB5 in 5 out of 5 paired samples, and MS2 inactivation was greater than ΦX174 in 5 out of 6 paired samples. MS2 was inactivated to a greater extent than T4 in 4 out of 7 paired samples. Relative to CVB5, the LRVs for MS2 were 0.6-0.9 higher for an O_3_:TOC ratio of 0.1 and 1.1-1.9 higher for an O_3_:TOC ratio of 0.3. These results further suggest that MS2 is not an effective surrogate for CVB5 in wastewater treatment with sub-residual ozone.

Paired experiments in Plant A and B wastewater comparing CVB5 and ΦX174 indicated a strong, nearly 1:1 correlation across the tested O_3_:TOC range (R² = 0.97, slope = 1.01, p ≈ 1.3×10⁻^5^). This relationship was explored further with paired experiments in an additional wastewater (**Figure 2B**). The mean LRVs for ΦX174 were consistently less than or equal to the mean LRVs for CVB5 under all ozone dosing conditions. Combined, these results demonstrate that ΦX174 reflects CVB5 inactivation under sub-residual ozone treatment conditions, supporting its use as a representative surrogate for developing a sub-residual ozone crediting framework.

Previous studies comparing surrogates and enteroviruses in ozone treatment have primarily focused on the relative magnitude of second order inactivation rate constants measured in buffers. For example, Wolf et al. (2018) reported a second order rate constant trend of MS2 > ΦX174 ≈ T4 > CVB5 in buffered laboratory waters [24]. Similarly, using a quench flow system, Torii et al. (2020) assessed the relative rate constants of viruses in buffered waters and reported the following trend: MS2 > CVB5 Faulkner > ΦX174 [46]. Consistent with these studies, our results also suggest that MS2 and T4 have higher susceptibility to ozone compared to CVB5. In contrast to the Wolf et al. (2018) results, our results and those from Torii et al. (2022) suggest that ΦX174 shares matching or lower susceptibility compared to CVB5. Differences between studies likely stem from variations in water matrices and the ranges of ozone doses used. Our results suggest that ΦX174 is an appropriate surrogate for a conservative human virus in a sub-residual ozone crediting framework.

### 3.3 ΦX174 INACTIVATION IN MULTIPLE WASTEWATERS

Previous research by Gamage et al. (2013) observed a broad range of MS2 inactivation, spanning LRVs of approximately 1 to 4 at an O_3_:TOC ratio of 0.25 across five different secondary effluents from diverse geographic regions [9]. This variability suggests that site-specific water quality characteristics may contribute to observed differences in disinfection performance. We therefore evaluated the inactivation of conservative surrogate ΦX174 across secondary effluent from four geographically diverse wastewater treatment plants to determine if a similar range of variability occurs for this surrogate and to assess whether other measured water quality parameters could explain observed differences in performance. These experiments characterize disinfection performance across a range of effluent matrices and provide the empirical foundation for a sub-residual ozone crediting framework.

Replicate samples from the same plant were collected on different days to incorporate a range of water quality conditions. ΦX174 inactivation at each dose was compared across the four individual treatment plants (**Figure 3**). We observed LRVs of approximately 1 at an O_3_:TOC ratio of 0.1, 2 at 0.2, 3.5 at 0.3, and >4 at 0.4. At each O_3_:TOC ratio, the results remained consistent across the four plants despite variations in water quality (**Table S4**). For example, the secondary effluent from Plant C had an average TOC concentration of 9.1 mg-C/L, while the secondary effluent from Plant B had an average TOC concentration of 8.2 mg-C/L. Additionally, the secondary effluent from Plant D had an average turbidity of 0.63 NTU, while the secondary effluent from Plant C had an average turbidity of 1.20 NTU. As demonstrated in **Figure 3**, the ΦX174 inactivation ranges observed for replicates within a single treatment facility were similar to the ranges observed across all facilities. For example, at an O_3_:TOC ratio of 0.2, the LRV range for ΦX174 with Plant A secondary effluent was 1.5 to 2.4, while the range across all four plants (A-D) was 1.5 to 2.5. The LRV range for each dose across the different facilities was between 1 to 4, which is the same range observed for MS2 in the Gamage et al. (2013) dataset [9]. The results suggest that for ΦX174 inactivation under low ozone dose scenarios, a single parameter like O_3_:TOC ratio may be adequate for controlling ozone process performance (i.e., achieving virus LRV targets) across diverse secondary effluents. However, it is worth investigating if the addition of other measured parameters improves the strength of the relationship to provide greater regulatory assurance. In the following sections, we evaluate the relationships between individual parameters before determining if a multiparameter approach offers enhanced predictive value.

**Figure 3.**
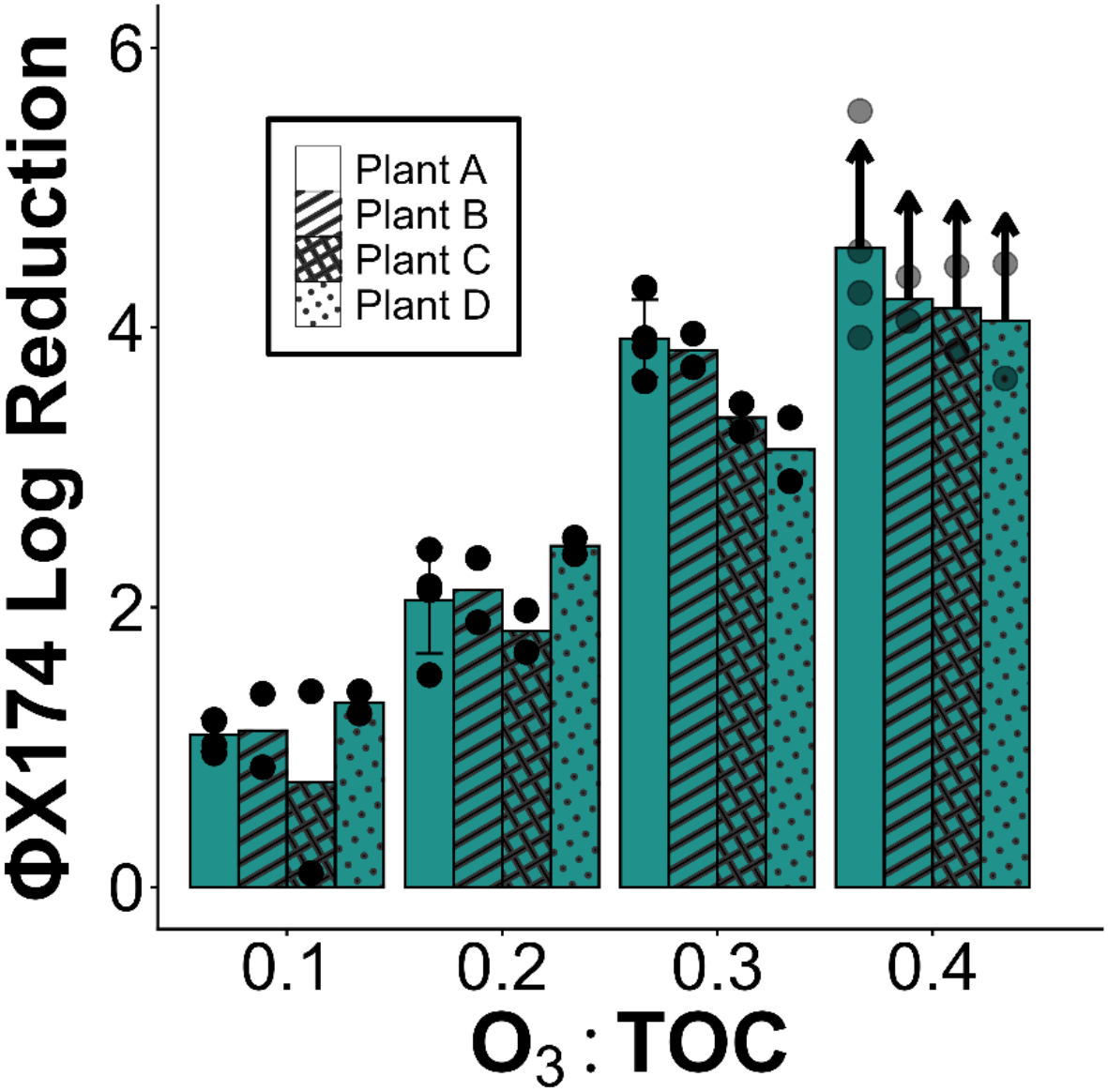
Average ΦX174 inactivation in ozone disinfection batch reactor experiments with secondary effluent taken at four different treatment facilities (Plants A-D). Data points represent log reduction values (LRVs) for individual experimental replicates, and bars represent the average of two or more replicates. When the post-treatment ΦX174 concentration was below the assay’s limit of quantification (LOQ), an imputed concentration of 0.5×LOQ was used to calculate the LRV, log_10_(N_0_/(0.5×LOQ)), where N_0_ is the initial ΦX174 concentration. These censored data points are shown as translucent to indicate that post-treatment concentrations could not be quantified and that the exact extent of inactivation could not be determined. Additional details are provided in **Method S2**. At an O_3_:TOC ratio of 0.4, all ΦX174 replicates were censored; therefore, the bars for this condition alone are both striped and translucent. Error bars represent ±1 standard error from the mean and are displayed for all bars where there are more than two unaveraged values (n > 2).

### 3.4 CORRELATIONS WITH ΔUV_254_ AND O_3_:TOC

We first evaluated the performance of individual monitoring parameters using single-parameter linear regression models. Pooled LRVs for ΦX174 from the four secondary effluents demonstrated a strong correlation with O_3_:TOC ratio (**Figure 4B**; R^2^ = 0.89) and a positive correlation with absolute ΔUV_254_ (**Figure 4A**; R^2^ = 0.70). The decrease of ΔUV_254_ absorbance following ozone exposure is driven by the chemical reactions that break down and modify effluent organic matter [22]. Because these same oxidative processes are responsible for both the transformation of organic chromophores and the inactivation of viruses, ΔUV_254_ could serve as a real-time indicator of disinfection performance.

**Figure 4.**
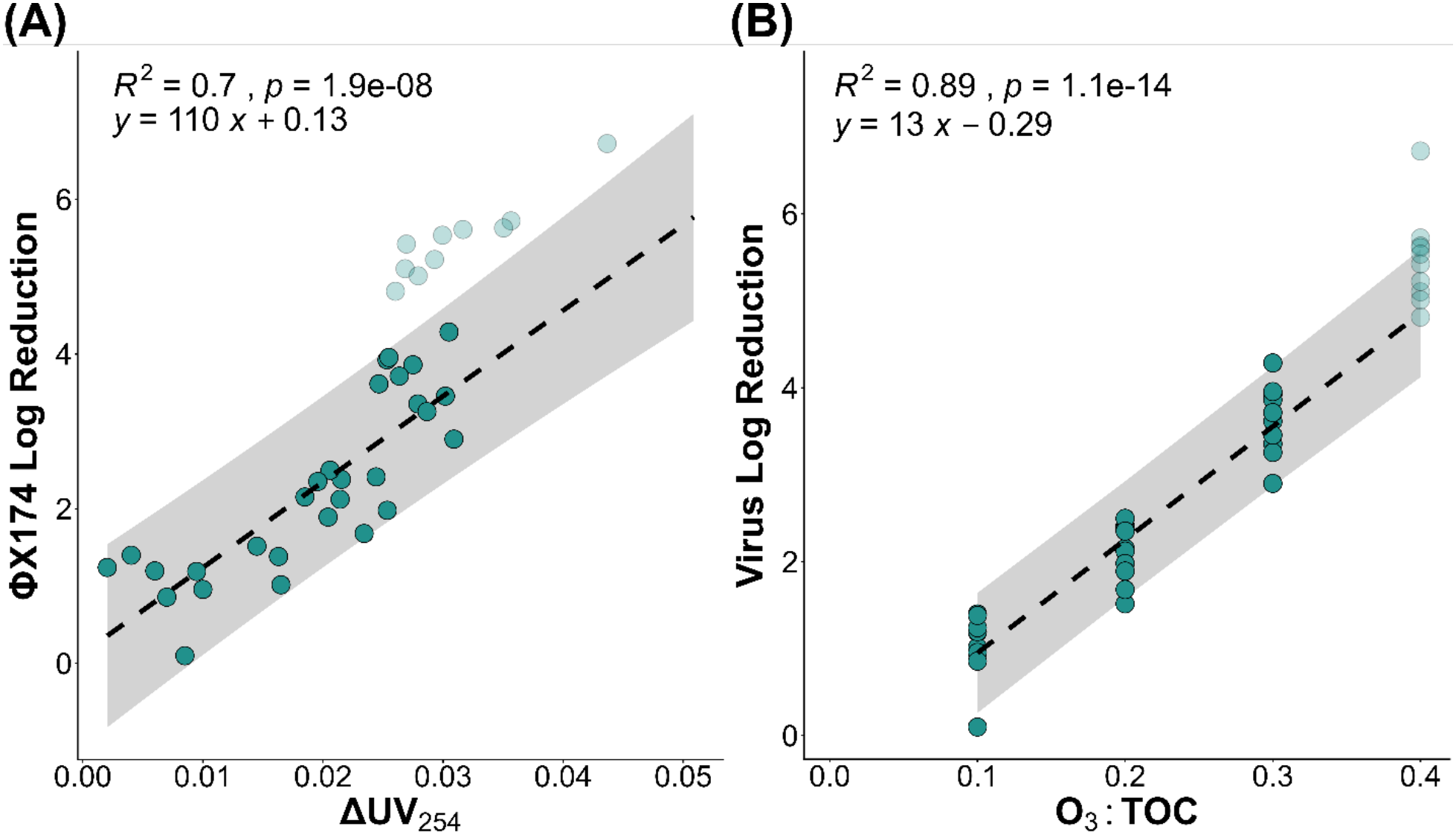
Linear regressions of ΦX174 LRV with (A) ΔUV_254_ (UV_254,Initial_ -UV_254,Final_) (cm^-1^) and (B) O_3_:TOC ratio in secondary effluents from all four wastewater treatment plants (A-D) with 90^th^ percentile prediction intervals indicated with grey bands. The linear regressions were only generated with data within the dynamic range of the virus culture assays and where ΔUV_254_ > 0. Translucent data points indicate the measured LRVs were outside the respective virus’ dynamic range and thus censored. Briefly, when the post-treatment virus concentration was below the assay’s limit of quantification (LOQ), an imputed concentration of 0.5×LOQ was used to calculate the LRV, log_10_(N_0_/(0.5×LOQ)), where N_0_ is the initial virus concentration. These values are estimates rather than exact measurements of inactivation. Additional details are provided in **Method S2**.

Similar relationships have been observed in previous studies, though with ozone dosing at higher O_3_:TOC ratios. For example, Hogard et al. (2023) reported positive correlations between coliphage inactivation in a single source water (same as Plant D) and ΔUV_254_ (R^2^ = 0.78) and O_3_:TOC ratio (R^2^ = 0.74) for O_3_:TOC ratios between 0.25 and 1.0 [21]. Gerrity et al. (2012) identified positive correlations for MS2 inactivation in pooled data from multiple plants across the world with ΔUV_254_ (R^2^ = 0.71) and ΔTF (R^2^ = 0.78) for O_3_:TOC ratios ranging from 0.25 to 1.5 [20].

Gamage et al. (2013) and Hogard et al. (2023) both observed higher LRV variation at lower ozone doses (i.e., O_3_:TOC ≤ 0.5) [9], [21]. The LRV convergence at higher ozone doses (i.e., O_3_:TOC = 0.75 - 1.0) likely masks site-specific or temporal variability since the dynamic range of the virus assays had generally been exceeded, thereby leading to clustering of censored LRVs. This could overstate the predictability of the monitoring framework at these higher O_3_:TOC ratios. In contrast, Hogard et al. (2024) observed high variability in their observed coliphage inactivation at all O_3_:TOC ratios (0.25 - 1.0) and lower LRVs overall compared to the current study [22]. These discrepancies can potentially be attributed to a variety of factors, including, but not limited to, overestimation or underestimation of the nitrite concentration at the time of dosing, hydraulic considerations inherent to the pilot-scale sidestream injection and ozone contactor design, and the evaluation of two distinct viruses (i.e., MS2 ((+)ssRNA) and T1UV (dsDNA)) for which data was collectively assumed to represent the coliphage group. This current study focuses on a specific bacteriophage (ΦX174) serving as a surrogate for a conservative human virus (CVB5) and specifically within the sub-residual dosing range (O_3_:TOC = 0.1 - 0.4). Focusing the current study on these attributes was intended to address the high variability previously reported under these low ozone dosing conditions (**Figure 5**). Below an O_3_:TOC ratio of approximately 0.5, the inactivation variability is less than that above a ratio of 0.5 [9], [21], [22], [47]. Above an O_3_:TOC ratio of approximately 0.5, other operational and water quality parameters may need to be considered in conjunction with O_3_:TOC ratio when developing an alternative ozone crediting framework.

**Figure 5.**
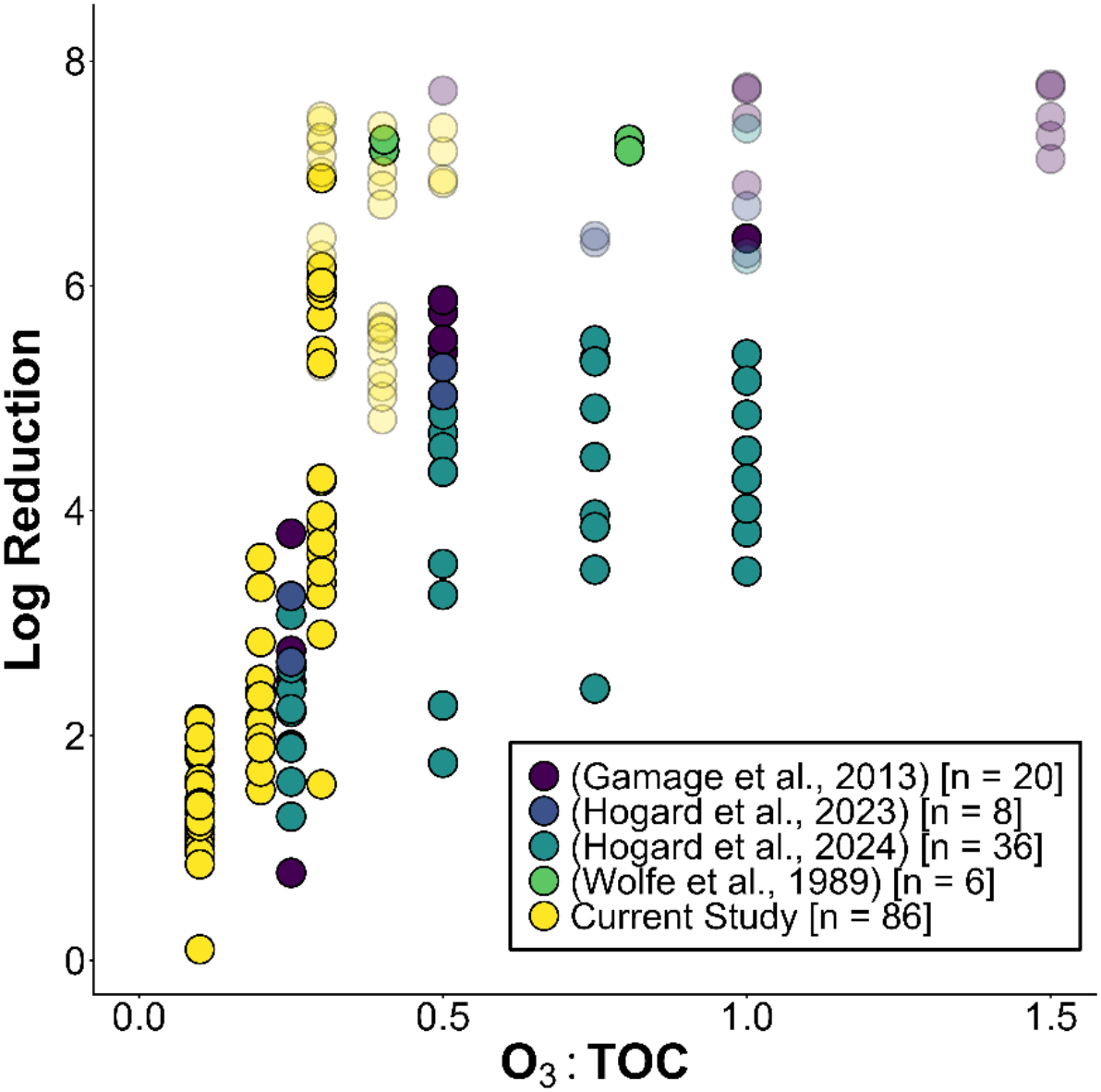
Comparison of coliphage (MS2, T4, and ΦX174) inactivation in this study to coliphage inactivation reported in the literature [9], [21], [22], [47]. Data was extracted from the literature studies using DigitizeIt 2.6.6 software [48]. Translucent data points indicate that the measured virus LRV was outside the respective dynamic range and thus censored. Additional details are provided in **Method S2**.

Overall, by demonstrating that ΦX174 inactivation remained clustered and highly correlated within the low ozone dose range (O_3_:TOC ≤ 0.4), these results confirm that ΔUV_254_ and O_3_:TOC are valuable surrogate parameters that could be used to award virus LRV credits in potable reuse applications. To ensure maximum predictive accuracy for a potential national framework, we subsequently investigated if the inclusion of both parameters provided meaningful additive value compared to using them as individual single-parameter models. However, comparing corrected Akaike information criterion (AICc) values for models containing each parameter individually and both parameters together suggests no additive benefit to using both parameters together (**Table S5**). Despite there being negligible statistical benefit to using both ΔUV_254_ and O_3_:TOC to award virus LRV credits during sub-residual ozone treatment, there are practical benefits. ΔUV_254_ absorbance can be measured in real-time using on-line sensors and is directly linked to process performance. In fact, a sudden change in ΔUV_254_ absorbance might be indicative of off-specification conditions, including an unexpected change in ozone dosing and/or ozone demand (e.g., spike in TOC or nitrite concentration in the feed water). However, ΔUV_254_ absorbance is an indirect water quality parameter that cannot be directly manipulated to reach treatment objectives. On the other hand, O_3_:TOC ratio is an operational parameter that can be monitored in near-real-time (individually in terms of ozone dose and TOC concentration) and adjusted (i.e., by increasing ozone dose) to align with pathogen inactivation targets. This adjustment can be applied to address changes in feed water quality, to limit bromate formation, and to optimize treatment efficiency or reduce ozone generation costs. However, O_3_:TOC ratio in isolation cannot be used to verify process performance and alert operators to an off-specification condition.

By including both parameters in a potential crediting framework, treatment facilities would be able to establish ozone dosing setpoints based on O_3_:TOC ratio, considering it exhibited a stronger correlation with virus LRV, while also verifying ozone process performance in real-time with ΔUV_254_ absorbance. Operating in the sub-residual ozone dosing region would help limit bromate formation, but it would also hinder a potable reuse system’s ability to achieve other treatment goals, such as oxidation of more persistent organic contaminants [49], [50] or inactivation of more persistent pathogens, namely *Giardia* cysts and *Cryptosporidium* oocysts [51], [52], [53]. Regardless, treatment facilities have three essentially equivalent options ((1) ΔUV_254_ only, (2) O_3_:TOC only, and (3) ΔUV_254_ and O_3_:TOC) that they can use interchangeably to achieve their target virus reduction goals based on their dosing controls and monitoring capabilities.

## 4. CONCLUSIONS

This study presents a robust dataset that demonstrates the significant contribution of sub-residual ozone treatment to virus inactivation. While it only evaluated inactivation in unfiltered secondary effluent, it provides a conservative estimate of virus LRV. Comparable data in filtered secondary effluent might reveal greater achievable levels of virus LRVs. In terms of virus resistance to ozone treatment, this study demonstrates that ΦX174 ∼ CVB5 > MS2 > T4. Thus, ΦX174 is representative of the human enteric virus CVB5, which has public health and regulatory relevance and has been shown in literature (and here) to be resistant to common chemical disinfection practices. The bacteriophage ΦX174 is also easy and safe to work with in most laboratory settings, allowing for high-throughput experimentation that can inform development of LRV crediting frameworks. Although other bacteriophages such as MS2 have frequently been used in past ozone disinfection studies, recent literature and the current study demonstrate that ΦX174 is a preferred surrogate due to its greater resistance and conservatism in terms of regulatory crediting. Thus, ΦX174 should be used in future ozone disinfection studies focused on viruses. If the dynamic range of the ΦX174 culture assay can be expanded in these future studies, it might also be possible for them to demonstrate >6 logs of ΦX174 inactivation, which would allow sub-residual ozone treatment to obtain the maximum 6-log credit that can be awarded to an individual treatment process in DPR applications (22 CCR 64669.45(a)(2)). This study also demonstrates that ΔUV_254_ and O_3_:TOC are good single-parameter surrogates for predicting virus inactivation and that the combination of these two parameters can provide a real-time, adjustable framework for targeting desired virus LRVs (O_3_:TOC ratio) while also verifying ozone process performance (ΔUV_254_).

In summary, this study provides a foundation for developing a novel, alternative crediting framework for ozone treatment in the sub-residual ozone dosing range. This study specifically shows that this alternative framework could replace the current focus on ozone Ct for estimating virus LRVs during sub-residual ozone dosing. However, this framework also has potential to supplement or replace ozone Ct under high ozone dosing conditions or when ozone processes are supplemented with hydrogen peroxide to expedite advanced oxidation reactions. By extending virus LRV crediting to the sub-residual ozone dosing range, and also to higher LRVs than those typically targeted by conventional drinking water systems (i.e., LRVs > 4), this alternative framework would allow AWT facilities to meet the stringent pathogen criteria included in DPR regulations. This alternative framework might also help utilities to better manage other water quality objectives, such as reducing bromate formation.

## Supporting information

Supplementary Information Datasheet

## CRediT AUTHORSHIP CONTRIBUTION STATEMENT

**Delaney Snead:** Conceptualization, Methodology, Data curation, Investigation, Writing – original draft, Writing – review & editing, Visualization; **Anna Kilts:** Methodology, Writing – original draft; **Mira Chaplin:** Writing – review & editing; **Lars Andersland:** Data curation, Visualization, Writing – review & editing; **Daniel Gerrity:** Conceptualization, Writing – review & editing; **Charles Haas:** Conceptualization, Writing – review & editing; **Brian Pecson:** Conceptualization, Writing – review & editing; **Adam Olivieri:** Conceptualization, Writing – review & editing; **Krista R. Wigginton:** Conceptualization, Project administration, Resources, Writing – review & editing

## DECLARATION OF GENERATIVE AI

During the preparation of this work, the authors used ChatGPT to edit code. No other generative AI Sources were used. The authors take full responsibility for the content of this published article.

## ACKNOWLEDGEMENTS

This study was supported by U.S. EPA grant R840256 and U.S. NSF grant 2412389. It represents the authors’ views and not necessarily the official view of the U.S. EPA. We want to give special thanks to the individuals at each evaluated treatment facility for providing samples and to Alexis Bandy, Bryanna Correa, Avery Sanchez, Kira Zhao, and Joel Cline for their assistance with sample analysis.

