## Supplementary Information for "Building a Case to Credit Sub-residual Ozone Treatment for Virus LRVs"

*Corresponding author
Mailing address: Department of Civil and Environmental Engineering, 1351 Beal Ave., 181 EWRE, Ann Arbor, MI 48109-2125, USA. Phone: +1 (734) 763-2125; Fax: +1 (734) 764-4292; Email: kwigg@umich.edu


#### Table of Contents


**METHODS**
**Method S1.** Experimental Condition Selection
**Method S2.** Defining Dynamic Range
**Method S3.** Mycoplasma Quality Control Tests

**TABLES**
**Table S1.** Standard methods used to measure water quality parameters
**Table S2.** Summary of equipment used to measure water quality parameters
**Table S3.** Summary of virus characteristics
**Table S4.** Average water quality characteristics of unfiltered secondary effluent used in experiments
**Table S5.** AICc values for the models generated using only uncensored ΦX174 data with $\Delta UV_{254} > 0$

**FIGURES**
**Figure S1.** Water treatment process flow diagrams
**Figure S2.** Schematic of the experimental apparatus for batch reactor ozone inactivation experiments
**Figure S3.** Schematic of the experimental apparatus for ozone generation
**Figure S4.** Ozone decay plot
**Figure S5.** Impact of filtration on MS2 reduction

**REFERENCES**

### METHODS

**Method S1.** Experimental Condition Selection

These experimental conditions were selected because they fall within the typical water quality ranges for secondary effluent. The Code of Federal Regulations requires the pH during secondary treatment to be between 6.0-9.0 (40 CFR 133.102). The effluent temperature typically ranges between 20-40°C to maximize microbial growth and increase organic pollutant removal, but it can get as low as approximately 10°C in some geographical areas [1], [2]. While several studies have found that pH [1], [3], [4] and temperature [1], [5] can marginally impact measured virus inactivation, this typically occurs outside the pH and temperature ranges characteristic of secondary wastewater effluent [1], [6], [7].

**Method S2.** Defining Dynamic Range

In this paper, the dynamic range of an assay is defined as the difference between the log-transformed initial virus concentration ($N_0$) and the log transformation of half the limit of quantification (LOQ), equivalent to $\log_{10}(N_0/(0.5×LOQ))$. For bacteriophages, the LOQ is 30 PFU/mL, or a minimum of 3 countable plaques on the double agar plate containing 100 uL of the sample or sample dilution, and for coxsackievirus B5, the LOQ is 90.4 MPNCU/mL, or at least one positive well containing observable cytopathic effect. When the post-treatment virus concentration was below the LOQ, a value of 0.5×LOQ was substituted for the final virus concentration to calculate the log reduction value (LRV). These LRVs were treated as censored values.

**Method S3.** Mycoplasma Quality Control Tests

Mycoplasma is the smallest self-replicating microorganism and one of the most common contaminants in cell culture laboratories [8], [9]. When a cell culture is contaminated, the cells can exhibit a variety of conditions including chromosomal aberrations and breakage, reduced growth rates, and changes in DNA, RNA, and protein synthesis [10]. Because they are extremely small, they are very difficult to detect. To detect the presence of a mycoplasma infection, we used the Allprep PowerViral DNA/RNA Kit (Qiagen) to extract DNA from fully confluent LLC-MK2 cells (ATCC CCL-7) in a culture vessel and then the American Type Culture Collection (ATCC) Universal Mycoplasma Detection Kit to replicate it. The ATCC Universal Mycoplasma Detection Kit uses a proprietary mix of buffers, dNTPs, polymerase, and universal primers to identify the 16S rRNA coding region specific to over 60 species of *Mycoplasma*, *Acholeplasma*, *Spiroplasma*, and *Ureaplasma*. Gel electrophoresis was then used to detect the presence of extracted DNA products between 434-468 base pairs in size that indicate a culture is positive for mycoplasma [11], [12]. If a culture was positive for mycoplasma, it was soaked in 10% bleach and discarded. A new cell culture was then started from fresh LLC-MK2 cells.

More specifically, a ≥90% confluent LLC-MK2 cell monolayer was resuspended and transferred into fresh Gibco Media 199 (M199) media containing Earle's salts (Thermo Fisher 11-150-059) with 1% horse serum (Sigma-Aldrich H1270), 10 mL/L of 10,000 U/mL penicillin-streptomycin (Thermo Fisher 15-290-018), and 1 mL/L of250 mg/L amphotericin B (Thermo Fisher 15-140-122). The suspension was then centrifuged for 3 minutes at 13,000 RPM and 4ºC and the supernatant removed and discarded. This was repeated to remove any remaining supernatant, and the pellet was resuspended in lysis buffer, vortexed, and incubated for 15 minutes at 37ºC to lyse cells and degrade proteins. The suspension was then heated for 10 minutes at 95ºC to inactivate protease. Heated solution was then centrifuged for 5 minutes at 13,000 RPM and 4ºC. DNA was extracted from the supernatant using the Allprep PowerViral DNA/RNA Kit according to manufacturer’s instructions except for the bead beating steps [13].

A negative control was included to ensure there was no target DNA contamination, and a positive control was included to measure recovery and determine amplification success. Using a PCR thermocycler, all samples and controls were initially denatured for 1.5 minutes at 94°C and then cycled 20 times through 30 seconds of denaturation at 94°C, 30 seconds of annealing at 70-60.5°C, and 45 seconds of elongation at

72°C. The annealing temperature dropped by 0.5°C per cycle starting from 70°C. They then underwent 12 additional cycles of 30 seconds of denaturation at 94°C, 30 seconds of annealing at 60°C, and 45 seconds of elongation at 72°C. Lastly, they were elongated for 4 minutes at 72°C and held at 4°C until being run with gel electrophoresis using 3% agarose gel. The results of gel electrophoresis were analyzed to make sure the negative control and samples had no mycoplasma, while the positive control was checked to make sure it was positive for mycoplasma.

### TABLES

**Table S1.** Standard methods used to measure water quality parameters

| Parameter | Unit | Reference |
|---|---|---|
| Temperature | °C | Standard Methods 2550.B [14] |
| pH | - | Standard Methods 4500-H+ B [14] |
| Conductivity | μS/cm | Standard Methods 2510.B [14] |
| $UV_{254}$ Absorbance | $cm^{-1}$ | Standard Methods 5910.B [14] |
| Turbidity | NTU | Standard Methods 2130.B [14] |
| Total Organic Carbon | mg/L | Standard Methods 5310.B-C [14] |
| Total Alkalinity | mg/L as $CaCO_3$ | Standard Methods 2310.B & 2320.B [14] |
| Nitrate | mg-N/L | Standard Methods 4110.B [14] |
| Nitrite | mg-N/L | Standard Methods 4110.B [14] |
| Ammonium | mg-N/L | Standard Methods 4110.B [14], [15] |

**Table S2.** Summary of equipment used to measure water quality parameters

| Parameter(s) Measured | Product | Manufacturer/Supplier | Catalog No. | Resolution/ Accuracy |
|---|---|---|---|---|
| Temperature | Fisherbrand Traceable Full-Scale Thermometer | Fisher Scientific Company | 06-664-36 | 0.1°C*/ ±1°C |
| pH | Accumet AP110 Portable pH Meter | Fisher Scientific Company | 13-636-AP110 | 0.01/±0.01 |
| Conductivity | Traceable Expanded-range Conductivity Meter | Fisher Scientific Company | 15-077-977 | 0.01**/±1% |
| Turbidity | Hach 2100N Turbidimeter | Hach Company | 4700000 | 0.001**/ ±2-5%*** |
| Total Organic Carbon | ASI-V Shimadzu TOC analyzer | Shimadzu Corporation | - | - |
| Nitrate & Nitrite | Dionex ICS-2100 Ion Chromatography System | Thermo Fisher Scientific | - | - |
| Ammonium | Dionex DX-100 Ion Chromatograph | Dionex Corporation | - | - |
| $UV_{254}$ Absorbance | SPECORD 200 PLUS Double-beam Spectrophotometer | Analytik Jena GmbH | 823-0200P-2-R | 0.001/±0.010 - 0.003 A[ξ] |
| | GENESYS 150 UV-Visible Spectrophotometer | Thermo Fisher Scientific | 840-300000 | 0.001/±0.002 - 0.008 A[§] |

*0.1°C (-20°C - 200°C) and 1°C (200°C - 300°C)

**Resolution at the lowest range

***±2% of reading + 0.01 NTU (0 - 1000 NTU) and ±5% of reading (1000 - 4000 NTU)

[ξ] ± 0.010 A ultraviolet light range (190 – 400 nm) and ± 0.003 A (> 400 nm) visible light range photometric accuracy

[§] ±0.002 A at 0.5 A, ±0.004 A at 1.0 A, and ±0.008 A at 2.0 A

**Table S3.** Summary of virus characteristics

| Virus | Host | Genome Type | Genome Size (kb) | Virion Size (nm) | Morphology |
|---|---|---|---|---|---|
| MS2 | *E. coli* 15597 | (+)ssRNA | 3.6 | ~30 | Non-enveloped; icosahedral |
| ΦX174 | *E. coli* 13706 | ssDNA | 5.4 | ~30 | Non-enveloped; icosahedral |
| T4 | *E. coli* 11303 | dsDNA | 170 | ~90 | Non-enveloped; icosahedral; tailed |
| CVB5 | LLC-MK2 Original cells | (+)ssRNA | 7.5 | ~30 | Non-enveloped; icosahedral |

**Table S4.** Average water quality characteristics of unfiltered secondary effluent used in experiments

| Facility | ID | TOC | $NO_2^-$ | $NO_3^-$ | $NH_4^+$ | $UV_{254}$ | Turbidity | Total Alkalinity | Conductivity |
|---|---|---|---|---|---|---|---|---|---|
| AA | A | 8.80 | 0.134 | 16.52 | 0.064 | 0.163 | 1.00 | 123.3 | 1234.8 |
| YCUA | B | 8.08 | < DL | 11.36 | < DL | 0.136 | 0.83 | 117.6 | 1257.0 |
| NCWRP | C | 9.05 | < DL | 2.17 | 0.545 | 0.159 | 1.20 | 130.0 | 1268.4 |
| HRSD | D | 8.34 | < DL | 11.65 | < DL | 0.170 | 0.63 | 129.0 | 1346.8 |

**Abbreviations:** AA = City of Ann Arbor Water Resource Recovery Facility; YCUA = Ypsilanti Community Utility Authority Wastewater Treatment Plant; NCWRP = North City Water Reclamation Plant; HRSD = Hampton Roads Sanitation District’s SWIFT Advanced Water Treatment Plant; DL = Detection Limit

**Units:** Given in Table S1

**Table S5.** AICc values for the models generated using only uncensored ΦX174 data with $\Delta UV_{254} > 0$

| Model | AICc |
|---|---|
| $O_3$:TOC | 35.00 |
| $\Delta UV_{254}$ | 63.92 |
| $O_3$:TOC and $\Delta UV_{254}$ | 37.54 |

### FIGURES

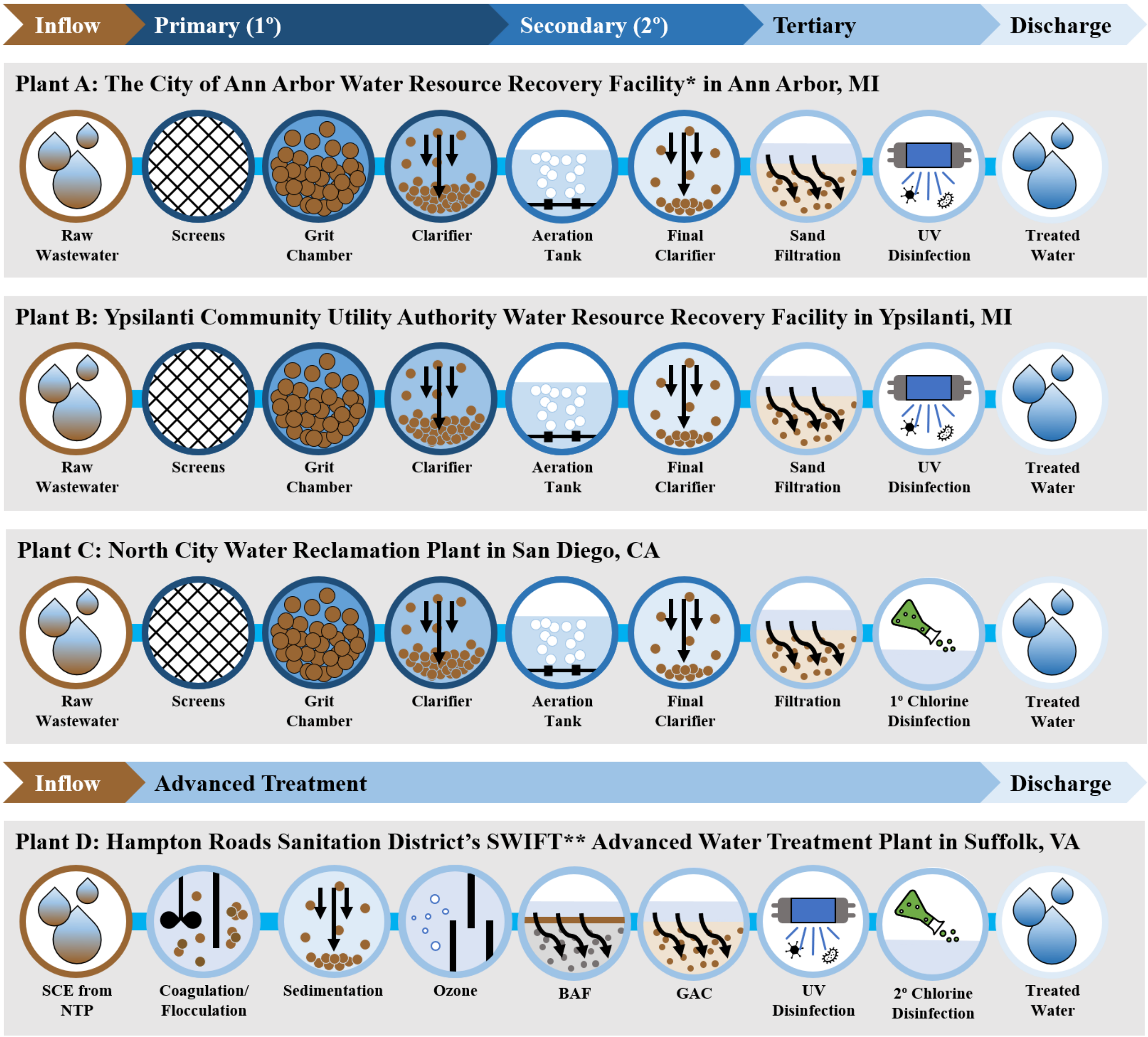



*Aeration follows an anoxic/anaerobic biological treatment system not depicted but used to achieve phosphorus removal.
**SWIFT: Sustainable Water Initiative for Tomorrow
BAC = Biologically Activated Carbon; BAF = Biologically Active Filtration; GAC = Granular Activated Carbon; UV = Ultraviolet; SE = Secondary Effluent; SCE = Secondary Clarifier Effluent; NTP = Nansemond Treatment Plant

**Figure S1.** Water treatment process flow diagrams for the Ann Arbor, MI (Plant A), Ypsilanti, MI (Plant B), San Diego, CA (Plant C), and Hampton Roads, VA (Plant D) wastewater treatment plants. Samples for this study were collected as grabs following secondary treatment (i.e., post-final clarifiers or the feed to the Hampton Roads SWIFT facility).

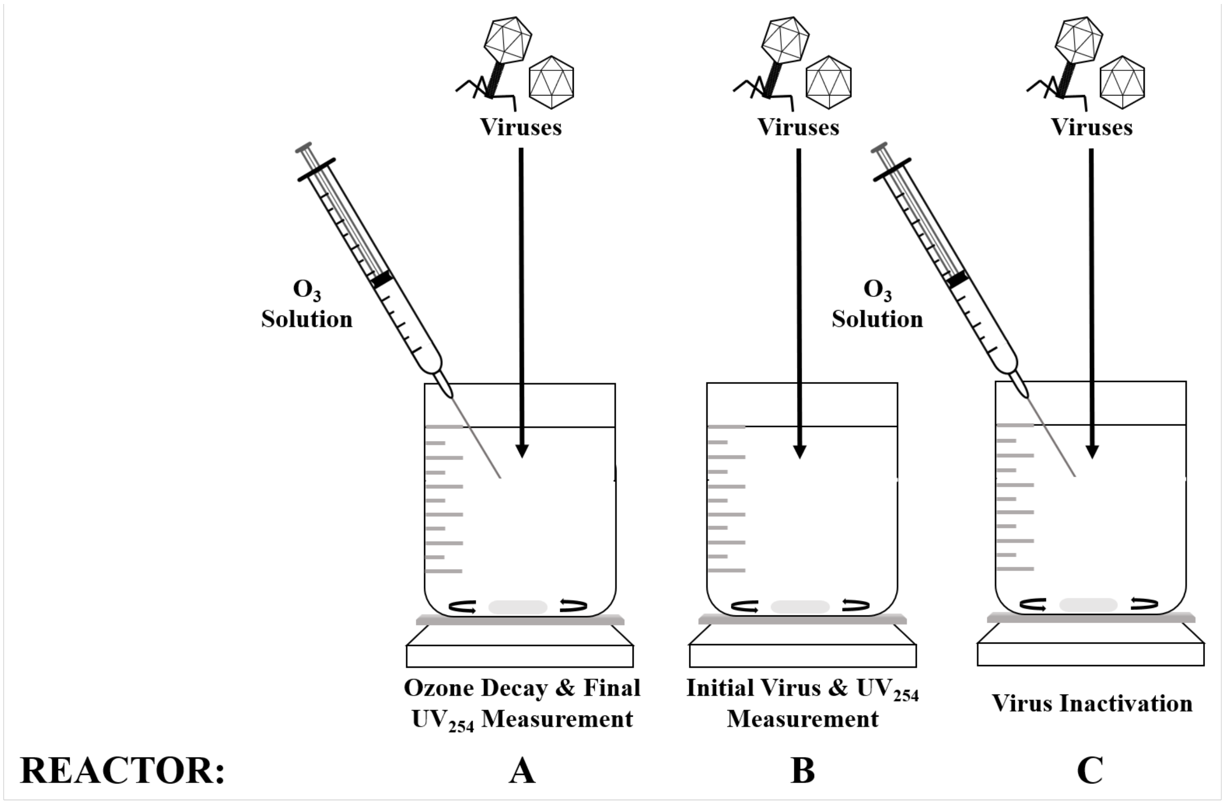



**Figure S2.** This is a schematic of the experimental apparatus utilized to conduct batch reactor ozone disinfection experiments. Each batch reactor was continuously stirred and maintained at 22°C. Reactor A was used to measure ozone decay and the final $UV_{254}$ absorbance measurement after all ozone residual disappeared. Samples from reactor A used for ozone residual measurements were quenched with an indigo solution and immediately analyzed using the indigo trisulfonate colorimetric method [14]. Samples used for $UV_{254}$ absorbance measurements were not quenched since no ozone was present and a quencher (e.g., sodium thiosulfate) would potentially interfere with the absorbance values [16]. Reactor B was used to measure the initial virus concentration and $UV_{254}$ absorbance in the absence of ozone. Virus decay was also evaluated in this reactor as a control to ensure no virus decayed during the experimental timeline when no disinfectant was present. The difference between the initial and final $UV_{254}$ absorbance measurements were then used to calculate the absolute $\Delta UV_{254}$. Reactor C was used to measure virus inactivation due to ozone disinfection. Samples from this reactor were quenched with 0.5 mL of a 100 mg/L sodium thiosulfate solution [14].

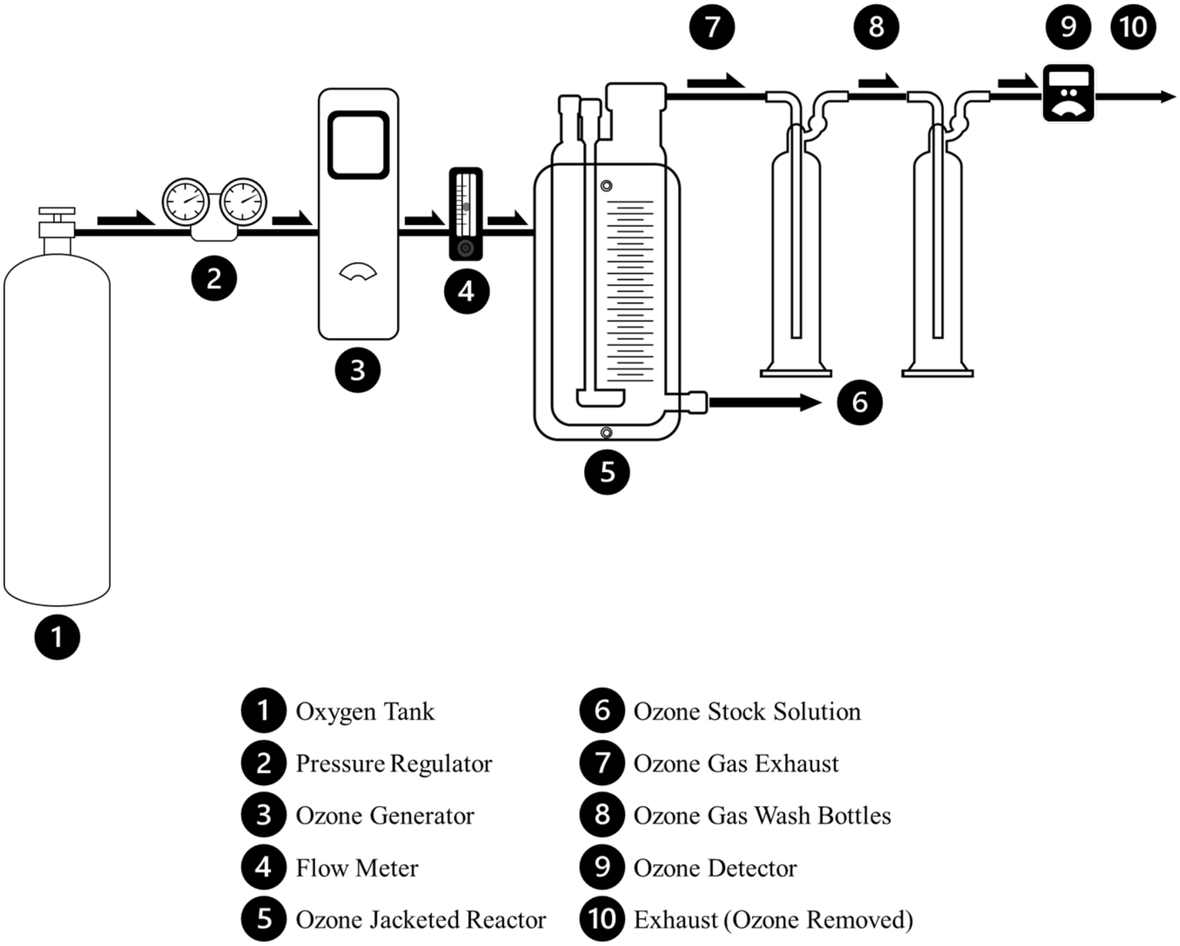



**Figure S3**. Schematic of the experimental apparatus for ozone generation.

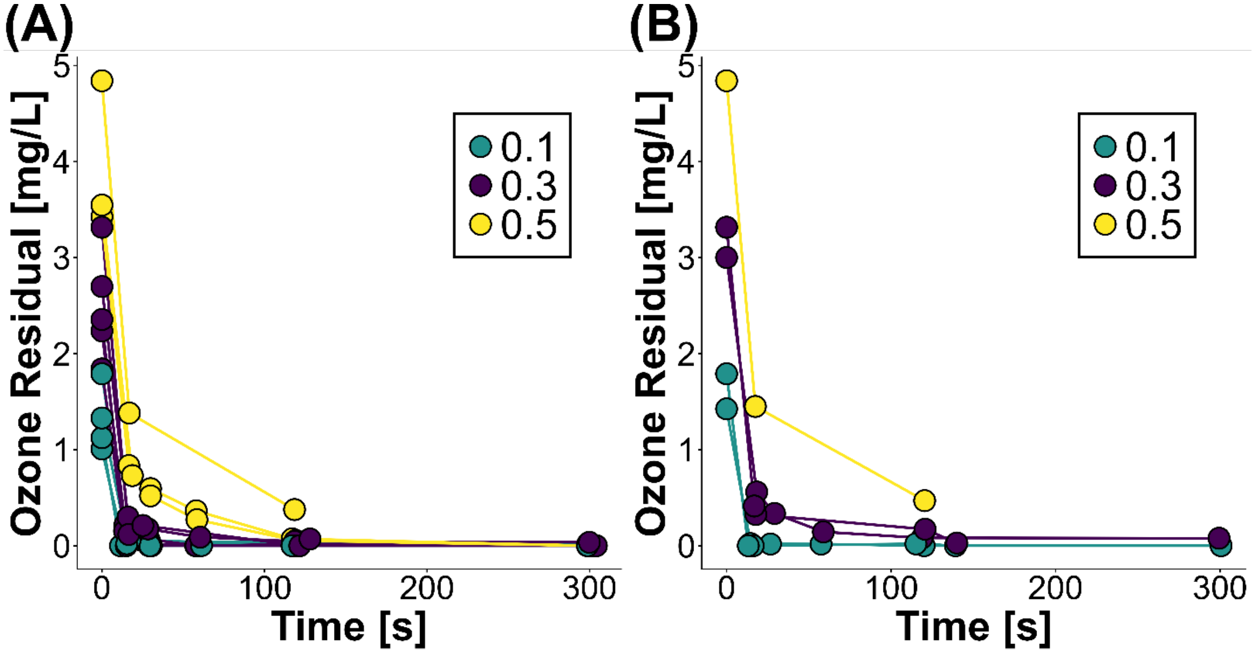


**Figure S4.** Ozone decay plot for (A) MS2 and (B) T4 experiments conducted in secondary effluent from Plant A.

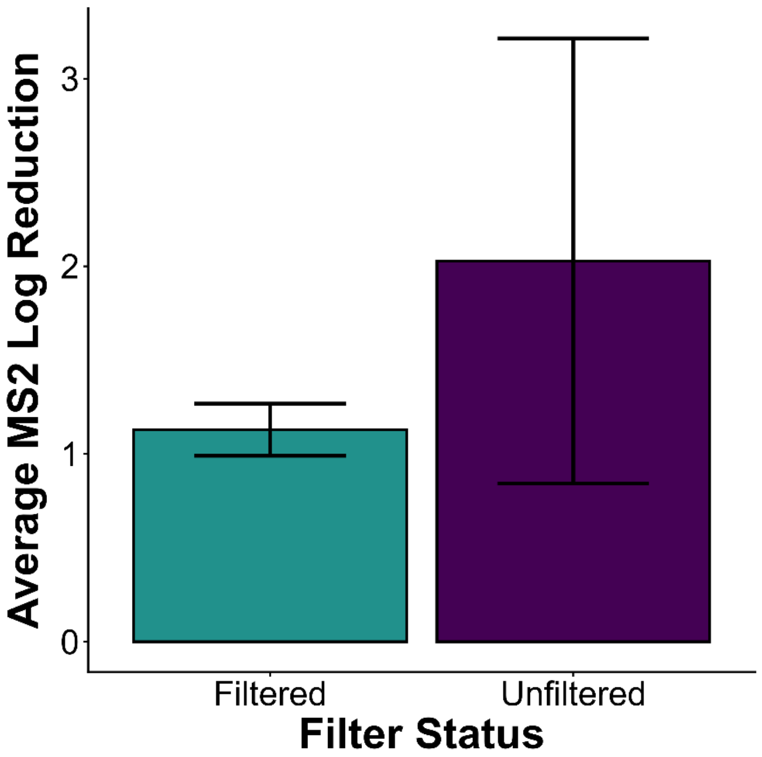


**Figure S5.** Impact of filtration on MS2 inactivation during sub-residual ozone treatment in secondary effluent from Plant A. Each bar represents the average LRV duplicate measurements taken at the final timepoint analyzed (300 seconds). A paired t-test comparing the filtered and unfiltered virus log reduction values (LRVs) at each time point (15, 30, 60, 120, or 300 seconds) determined that there was no statistical difference in the unfiltered and filtered LRV data at each timepoint ($p > 0.05$). Error bars represent $\pm 1$ standard deviation from the mean.
